# Under-root placement of green waste compost creates a root-zone nutrient hotspot and advances fruit set in field-grown bell pepper

**DOI:** 10.64898/2026.12.18.775055

**Authors:** Tobias Körner, Davide Francioli, Maria Serwetnicka, Jana Zinkernagel

## Abstract

Placing compost directly beneath transplants could concentrate nutrients where young roots develop, but field evidence for vegetable crops is scarce. In an organically managed field trial, we compared broadcast and under-root placement of municipal green waste compost at 10 and 30 t fresh matter·ha^−1^ with an unamended control in bell pepper (*Capsicum annuum* L.), with plant-available nitrogen equalised by fertilization. Soil properties to 0.6 m depth, plant growth, leaf chlorophyll and nitrogen balance indices, flowering, fruit set and yield were monitored throughout the season. Only the high rate placed under the root changed soil and crop markedly. It created a persistent root-zone hotspot: compared with the control, topsoil organic carbon and total nitrogen were 2.2–2.6 times higher in July and August, and extractable phosphorus and potassium and electrical conductivity were also higher. Plants were slightly shorter two to three weeks after planting, but had higher chlorophyll and nitrogen balance indices in June, flowered earlier and carried more fruits by early July. Marketable yield until mid-August did not differ among treatments, whereas total dry matter was 11% higher than in the control. Broadcast application and the low rate had minor effects. Under-root placement thus concentrates compost-derived nutrients in the rooting zone and advances reproductive development; whether this translates into higher marketable yield needs to be tested over a full harvest season and at lower application rates.

## Introduction

Global vegetable production faces the challenge of meeting the dietary needs of a growing population, projected to reach 10 billion people, while increasingly relying on plant-based diets and potentially more intensive farming practices (FAO 2018). Intensive vegetable farming, however, requires substantial ecological resources and can reduce soil organic matter (SOM), compromising soil health, sustainability, and climate change mitigation and adaptation. Sustainable farming systems should therefore reduce external inputs, use available resources efficiently without depleting them, and minimize environmental impacts such as nitrogen losses (FAO 2017).

In open-field vegetable production, improving synergistic soil–plant interactions is essential for creating favorable growing conditions. Practices such as organic soil amendments, cover cropping, and reduced tillage support this goal (Norris and Congreves 2018). Compost application can enhance crop productivity by increasing SOM and improving soil properties related to water and nutrient availability, root growth, and plant health, including bulk density, porosity, aggregate stability, and soil moisture (Norris and Congreves 2018; Morra et al. 2021; Körner et al. 2026). Repeated compost application can also increase soil organic carbon (SOC) in vegetable cropping systems and offset seasonal SOC declines more effectively than cover crop incorporation alone (Norris and Congreves 2018; Körner et al. 2026).

Organic amendments promote increases in microbial biomass and alter rhizosphere microbial communities (Francioli et al. 2016; Azeem et al. 2020; Vido et al. 2024; Wei et al. 2024). Alongside these biological effects, compost supplies nutrients and can improve nutrient availability and use efficiency (Aram and Rangarajan 2005; Evanylo et al. 2008; Hepperly et al. 2009; Steel et al. 2012; Long et al. 2017; Cercioglu 2019; Mu et al. 2020). However, many reported benefits were achieved with high compost application rates, which may exceed practical and regulatory limits and increase the risk of nutrient losses.

Composts such as municipal green waste compost (GWC), manure compost, or vermicompost are usually incorporated into the topsoil, sometimes at rates of 40–45 t·ha^−1^·yr^−1^ (Zhao et al. 2014; Eo and Park 2019; Chen et al. 2022). In contrast, lower application rates may provide limited short-term yield benefits when applied by broadcasting. For example, rates of 31 t·ha^−1^ over three years (Evanylo et al. 2008) and 10–15 t·ha^−1^·yr^−1^ (Ebrahimi and Zinkernagel 2023; Körner et al. 2026) did not increase yield. This highlights the need for application strategies that improve the efficiency of nutrient use without relying on large compost quantities.

Targeted placement of organic amendments below the soil surface may help achieve this by concentrating nutrients near the root zone. Evidence from deep fertilizer placement studies indicates improvements in crop nutrient acquisition, productivity, and yield (Nkebiwe et al. 2016; Wu et al. 2024). However, the effectiveness of deep placement depends on soil and plant type, climatic conditions, and crop management (Ma et al. 2009), and its effects on root growth and nutrient uptake across crop development stages remain insufficiently understood. Developing management practices adapted to specific vegetable crops and local conditions is therefore important for reducing environmental impacts (Tei et al. 2020; Wu et al. 2025; Kesamreddy et al. 2026). Subsurface placement can also change soil bacterial communities (Vido et al. 2024), and in the field trial used for the present study, deep compost placement shifted the rhizosphere bacterial community of bell pepper and enriched taxa with predicted nitrogen-cycling functions (Córdoba-Agudelo et al. 2026). In sorghum, subsurface placement of a low compost rate produced yields similar to twice the amount of compost applied by broadcasting (Guindo et al. 2022).

This study investigated whether targeted under-root placement of GWC improves localized nutrient supply and soil–plant interactions in field-grown bell pepper. Low and high application rates were compared for both placement methods, focusing on soil carbon and nutrients in the root zone, early plant growth, nitrogen status and reproductive development. Monitoring soil properties and plant development throughout the growing season allowed us to assess how treatment effects changed over time.

## Materials and Methods

### Experimental design and treatments

A field experiment was conducted at the organically managed experimental site of Geisenheim University, Germany (49.983403° N, 7.960523° E; 95 m a.s.l.), from May to August 2023, with open-field bell pepper (*Capsicum annuum* L. cv. ‘Fritz G740’; Bingenheimer Saatgut, Echzell, Germany). A two-factorial treatment structure comprised two compost placement methods (broadcast and under-root) and two application rates (10 and 30 t fresh matter (FM)·ha^−1^), together with an untreated control, resulting in five treatments. The experiment followed a randomized block design with four replicates, comprising 20 plots of 12 m^2^ (10.0 × 1.2 m), each containing 44 plants. Green waste compost was used for all compost treatments; its chemical composition is provided in Supplementary Table S1. Rhizosphere bacterial communities of the control and the two 30 t·ha^−1^ treatments in this trial were analysed in a companion study (Córdoba-Agudelo et al. 2026).

### Experimental site and crop management

The soil was classified as sandy loam. Before the experiment, the field was cultivated with spinach and bush beans in 2022, followed by a winter rye catch crop, which was incorporated into the topsoil. Initial soil properties are provided in Supplementary Table S2. Geisenheim has a temperate maritime climate, with average annual precipitation of approximately 500–650 mm. During the experimental period, precipitation totaled 137.6 mm, and mean air temperature was 19.8 ± 5.4 °C.

Bell pepper seeds were sown in the greenhouse on March 2, 2023, and seedlings were transplanted into the field on May 11 at a spacing of 0.45 m (Supplementary Methods S1). Compost was applied one day before transplanting (May 10). In broadcast treatments, compost was evenly distributed over the soil surface and incorporated into the upper soil layer. In under-root treatments, the respective compost quantity (0.272 or 0.818 kg FM per plant) was placed in the planting hole and covered with approximately 2–3 cm of soil before positioning the root ball on top. The control received no compost.

Fertilization was adjusted to achieve an equal plant-available nitrogen supply across treatments using the organic fertilizer Phytoperls^®^ (12% N; Beckmann & Brehm GmbH, Beckeln, Germany). An initial application of 50 kg N·ha^−1^ was applied at transplanting, followed by compensatory fertilization on June 12 based on plot-specific soil nitrate measurements, targeting a total nitrogen supply of 130 kg N·ha^−1^. Weeds were controlled manually, and irrigation was supplied through surface drip irrigation based on soil moisture measurements using tensiometers, with an irrigation threshold of −20 kPa. Precipitation and irrigation during the experimental period are shown in Fig. 1.

**Fig. 1.**
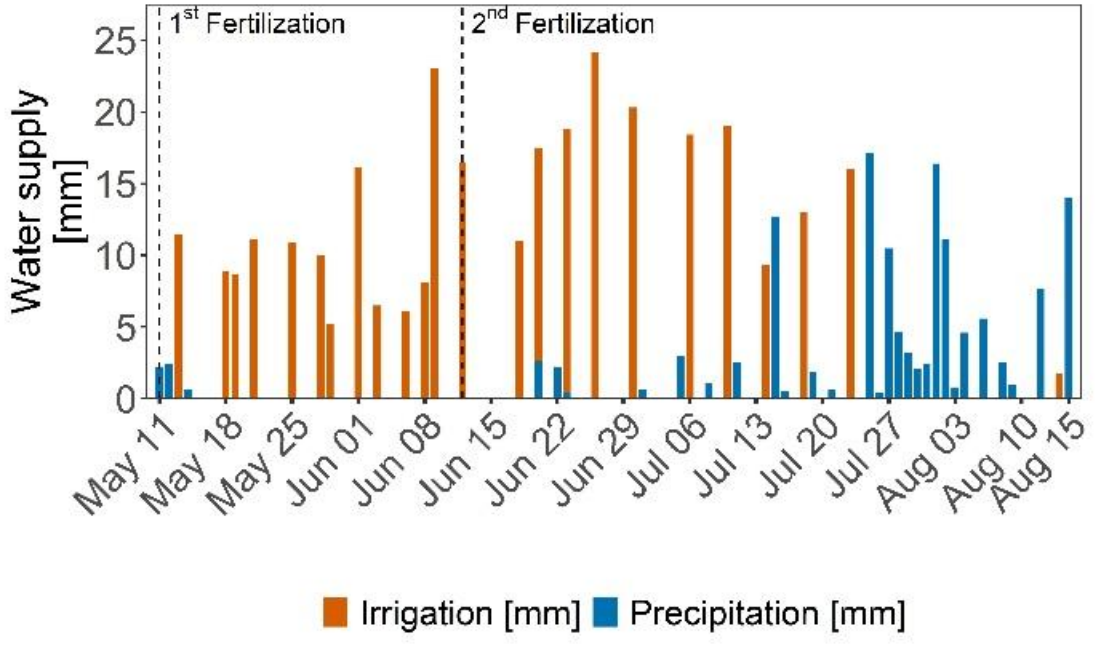
Precipitation and irrigation during the 2023 growing season, with fertilization events indicated

### Soil sampling and analyses

Soil samples were collected on four dates: May 4 (before planting), May 25, July 6, and August 9, 2023, from the 0–0.15 m and 0.15–0.30 m layers, and on July 6 and August 9 also from the 0.30–0.60 m layer. Six sampling locations per plot were selected adjacent to plant stems, using previously unassessed plants. Each location was sampled only once. Soil samples were collected using soil augers and subsequently homogenized for chemical analyses.

Soil nitrate (NO_3_^−^-N) was determined from fresh soil extracted with 0.0125 mol·L^−1^ CaCl_2_ (1:4 w/v) and analyzed photometrically using a flow injection analyzer (FIAstar 5000, Foss GmbH, Rellingen, Germany), following Bassler and Hoffmann (1997). Total soil nitrogen (N) and carbon (C) were determined by dry combustion using a CNS analyzer (Vario MAX cube, Elementar Analysensysteme GmbH, Langenselbold, Germany). Inorganic carbon was determined using the Scheibler method for samples with pH > 7, and SOC was calculated as the difference between total carbon and inorganic carbon. The soil C:N ratio was calculated from SOC and total nitrogen.

Available phosphorus (P_2_O_5_) and potassium (K_2_O) were extracted using calcium acetate lactate (CAL) solution. Phosphorus and potassium were determined photometrically and by flame photometry (FP8600, Krüss Optronic GmbH, Hamburg, Germany), respectively. Soil pH was measured potentiometrically in CaCl_2_ solution (SevenMulti™, Mettler-Toledo GmbH, Greifensee, Switzerland), and electrical conductivity (EC) was determined in distilled water extracts. Details of sample preparation and analytical procedures are provided in Supplementary Methods S1.

### Plant measurements and yield assessment

Plant height, flower number, and fruit number were assessed repeatedly on five selected plants per plot, starting on May 25 and continuing at weekly to biweekly intervals. Plant height was measured from the soil surface to the highest bud. Flowers and fruits were classified according to their developmental stage (Supplementary Methods S1). Ripe fruits were harvested weekly from July 10 onward when more than 90% of their surface had turned red. Fruits were classified as marketable or non-marketable based on visible defects, and fresh mass was recorded separately for both categories. At the final harvest on August 15–16, assessment plants were cut at soil level, the number of remaining flowers, fruit buds, and fruits was recorded, and the fresh and dry mass of green fruits and aboveground vegetative biomass were determined.

### Spectral measurements

Leaf chlorophyll index and nitrogen balance index (NBI) were measured non-destructively using a Dualex^®^ device (Pessl Instruments, Weiz, Austria). For each assessment plant, three measurements were taken on a young, fully expanded leaf without visible damage or discoloration, and their mean was used for statistical analysis. Measurements were conducted block-wise during the morning hours.

### Data analysis

Statistical analyses were performed in R (version 4.2.2). Linear mixed-effects models were fitted using the lme4 package (version 2.0.1), accounting for the experimental design and pseudoreplication through appropriate random effects. Device identity was included as a random effect for Dualex^®^ measurements. Compost placement (broadcast and under-root) and application rate (control, 10 and 30 t FM ha^−1^) were included as categorical fixed effects, including their interaction (placement × application rate). Treatment was considered as a categorical fixed effect, and treatment effects. Replicate plots were included as random effects, with pseudoreplicates nested within replicates where applicable. Device identity was included as a random effect for Dualex^®^ measurements. Fixed effects were evaluated using analysis of variance (ANOVA) with a significance level of α = 0.05 (rstatix package, version 0.7.2). Outliers in Dualex^®^ indices were identified and excluded using the interquartile range criterion. Post hoc pairwise comparisons were performed using estimated marginal means with Hommel adjustment (α = 0.05; emmeans package, version 1.10.7), and compact letter displays were generated using the multcomp package (version 1.4.28). Figures were produced using ggplot2 (version 4.0.0).

## Results and Discussion

### A persistent root-zone hotspot of carbon and nutrients under high-rate under-root placement

On May 4, before compost application, SOC, total N, pH, EC, CAL-extractable P and K and nitrate did not differ among the plots assigned to the five treatments in either layer (Supplementary Tables S3, S4). This initial comparability provides a basis for evaluating subsequent treatment-related differences.

The strongest and most persistent soil effect was found under the 30 t·ha^−1^ under-root treatment (Table 1, Fig. 2). In the 0–0.15 m layer, SOC was 2.79% compared with 1.25% in the control on July 6 and 2.03% compared with 0.78% on August 9, and total N was 0.23% compared with 0.09% and 0.16% compared with 0.07%, respectively. Total N was already higher than in the control on May 25 (0.23% vs 0.13%). By August 9, the hotspot had also extended into the 0.15–0.30 m layer, where SOC (1.30% vs 0.84%) and total N (0.12% vs 0.07%) were higher than in the control. The soil C:N ratio did not differ among treatments at any date, indicating that C and N entered the soil roughly in the proportion present in the compost (C:N 15).

**Fig. 2.**
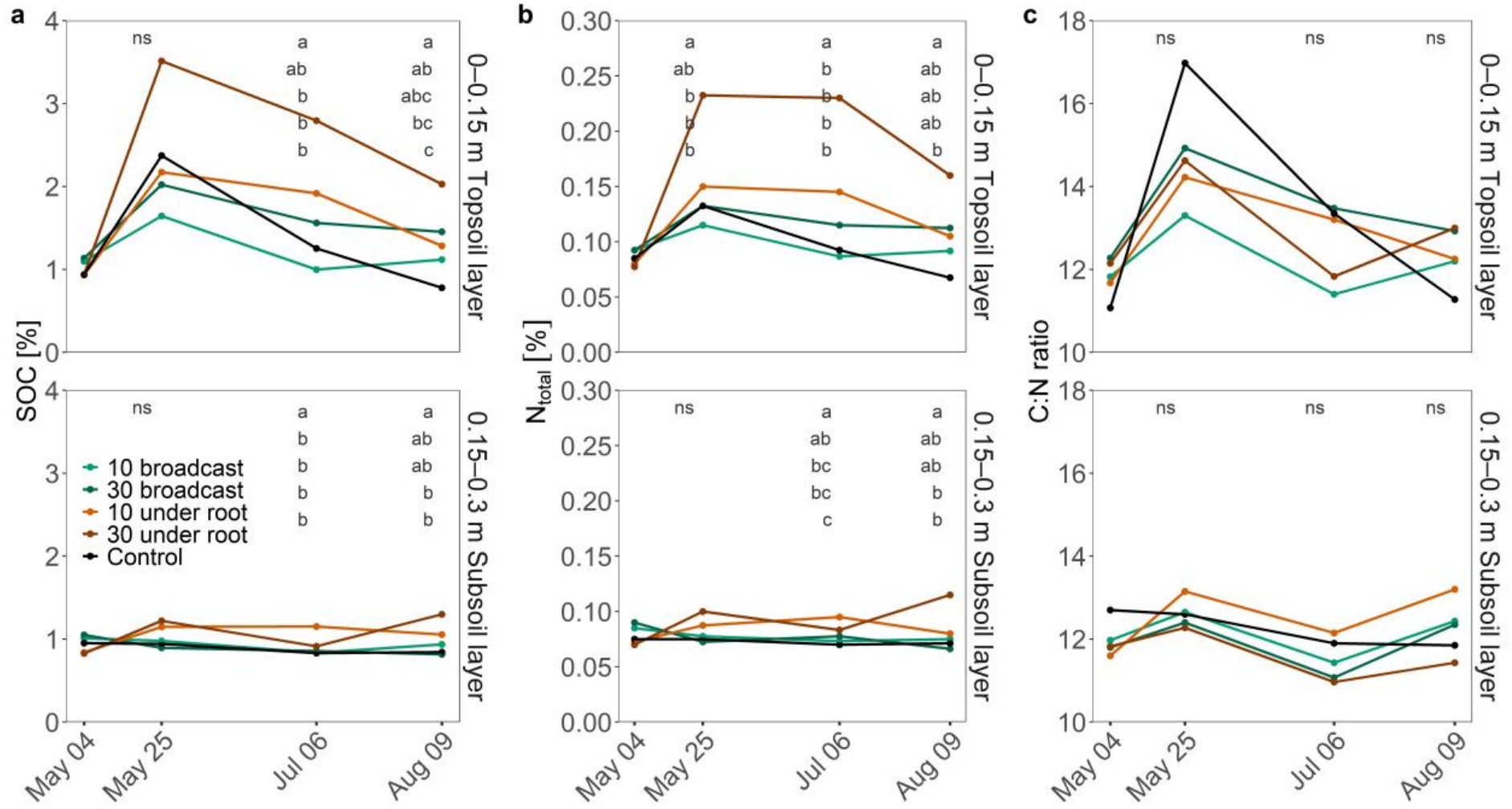
Mean soil organic carbon (SOC; a), total soil nitrogen (N total; b) and soil C:N ratio (c) in the 0–0.15 m (top) and 0.15–0.30 m (bottom) layers for the control and the 10 t·ha^−1^ broadcast, 30 t·ha^−1^ broadcast, 10 t·ha^−1^ under-root and 30 t·ha^−1^ under-root treatments. n = 2–4 plots per sampling date and treatment. Different letters indicate significant differences between treatments within a date (p < 0.05); ns, not significant. Before compost application (May 4), no parameter differed among treatments

**Table 1.** Key soil and plant variables under the control, 30 t·ha^−1^ broadcast and 30 t·ha^−1^ under-root compost treatments. Values are means; values marked with an asterisk differ significantly from the control (p < 0.05; letters in Supplementary Tables S3, S4, S6 and S7). Low-rate treatments are shown in the supplementary tables. SOC, soil organic carbon; CAL, calcium acetate lactate; EC, electrical conductivity; FM, fresh matter; DM, dry matter.

| **Variable (layer, date)** | **Control** | **30 t broadcast** | **30 t under-root** | **Unit** |
|---|---|---|---|---|
| SOC (0–0.15 m, Jul 6) | 1.25 | 1.56 | 2.79* | % |
| SOC (0–0.15 m, Aug 9) | 0.78 | 1.45* | 2.03* | % |
| Total N (0–0.15 m, Jul 6) | 0.09 | 0.12 | 0.23* | % |
| Total N (0–0.15 m, Aug 9) | 0.07 | 0.11 | 0.16* | % |
| SOC (0.15–0.30 m, Aug 9) | 0.84 | 0.82 | 1.30* | % |
| CAL-P<sub>2</sub>O<sub>5</sub> (0–0.15 m, May 25) | 63.4 | 66.3 | 78.4* | mg·100 g<sup>−1</sup> |
| CAL-P<sub>2</sub>O<sub>5</sub> (0–0.15 m, Aug 9) | 69.2 | 77.7 | 88.2* | mg·100 g<sup>−1</sup> |
| CAL-K<sub>2</sub>O (0–0.15 m, May 25) | 37.3 | 46.7 | 69.3* | mg·100 g<sup>−1</sup> |
| CAL-K<sub>2</sub>O (0.15–0.30 m, Aug 9) | 28.3 | 28.3 | 40.7* | mg·100 g<sup>−1</sup> |
| EC (0.15–0.30 m, May 25) | 92.1 | 94.3 | 145.5* | µS·cm<sup>−1</sup> |
| EC (0–0.15 m, Jul 6) | 121.7 | 157.0 | 182.0* | µS·cm<sup>−1</sup> |
| NO<sub>3</sub><sup>−</sup>-N (0–0.15 m, May 25) | 22.6 | 30.1 | 37.7 | kg N·ha<sup>−1</sup> |
| Marketable fruit FM (Aug 15–16) | 0.227 | 0.262 | 0.243 | kg·plant<sup>−1</sup> |
| Green fruit FM (Aug 15–16) | 1.304 | 1.344 | 1.478 | kg·plant<sup>−1</sup> |
| Total DM, fruits + shoots (Aug 15–16) | 0.190 | 0.201 | 0.210* | kg·plant<sup>−1</sup> |

These differences are most simply explained by the placement itself. At 30 t FM·ha^−1^, the compost supplied about 3.96 t C, 264 kg N, 133 kg P_2_O_5_ and 294 kg K_2_O·ha^−1^ (Supplementary Table S1). With under-root placement, this input was concentrated in the planting holes, directly where soil cores were taken. Accordingly, the 30 t·ha^−1^ broadcast treatment raised topsoil SOC significantly only on August 9 (1.45% vs 0.78%), and the 10 t·ha^−1^ broadcast treatment did not differ from the control. Placement thus did not add more C to the field, but created a zone in which C and nutrient concentrations were substantially higher than in the surrounding soil, directly within the developing root zone.

Notably, the absolute SOC concentrations in the control showed considerable temporal fluctuations, increasing from 0.94% on May 4 to 2.37% on May 25 before declining to 1.25% on July 6 and 0.78% on August 9. Such pronounced short-term fluctuations in a treatment without organic amendments are unlikely to reflect actual changes in the soil organic C pool alone and may partly reflect spatial heterogeneity and variability associated with soil sampling. This temporal variability also needs to be considered when interpreting changes in SOC concentrations under compost application. In particular, although SOC under 30 t ha^−1^ under-root placement declined from 3.51% on May 25 to 2.03% on August 9, the difference relative to the control remained remarkably consistent, ranging from 1.14 to 1.54 percentage points throughout this period. Thus, the decline in absolute SOC concentration cannot be attributed solely to compost decomposition, as a substantial decline was also observed in the control. Rather, the consistently higher SOC concentration relative to the control indicates that the localized enrichment associated with under-root compost placement remained detectable throughout the experimental period.

A single compost application can leave a lasting imprint on soil properties and soil biota (Heisey et al. 2022), and placing it near the roots keeps this enrichment concentrated in the rooting zone instead of distributing it across the plough layer. This agrees with the general finding that placement near the roots increases nutrient availability in the rooting zone compared with broadcasting (Nkebiwe et al. 2016), and that the depth and mode of incorporation of organic materials determine where and how strongly soil properties change (Li et al. 2022; Gan et al. 2023).

CAL-extractable P in the topsoil was higher under high-rate under-root placement than in the control on May 25 (78.4 vs 63.4 mg P_2_O_5_·100 g^−1^) and August 9 (88.2 vs 69.2 mg P_2_O_5_·100 g^−1^), whereas subsoil P did not differ. CAL-extractable K was higher in the topsoil on May 25 (69.3 vs 37.3 mg K_2_O·100 g^−1^) and in the 0.15–0.30 m layer on May 25 (43.5 vs 30.1 mg K_2_O·100 g^−1^) and August 9 (40.7 vs 28.3 mg K_2_O·100 g^−1^). The stronger and deeper K response reflects the higher K content of the compost (9.8 vs 4.4 kg·t^−1^ FM as K_2_O and P_2_O_5_) and the higher mobility of K, whereas compost-derived P is largely retained near the point of application. Compost is a relevant source of K and, to a lesser extent, P in vegetable systems (Cercioglu 2019; Mu et al. 2020); under-root placement concentrated these nutrients where plants could access them early in the season. Broadcast application did not affect P or K at either rate.

EC increased early in the layer where the compost was placed. On May 25, EC in the 0.15–0.30 m layer was 145.5 µS·cm^−1^ under high-rate under-root placement compared with 92.1 µS·cm^−1^ in the control, and it remained higher on August 9 (126.2 vs 100.5 µS·cm^−1^). In the topsoil, EC was numerically highest under this treatment on May 25 (298.5 vs 209.4 µS·cm^−1^, not significant) and significantly higher than in the control on July 6 (182.0 vs 121.7 µS·cm^−1^). Compost is a well-known source of soluble salts (Gondek et al. 2020), and the compost used here contained 4.03 g·L^−1^ salts. With under-root placement, young roots grew directly into this salt-enriched zone, whereas broadcasting diluted the same amount of salt across the topsoil, where no EC effect was detected.

Despite the higher total N, soil nitrate did not differ among treatments at any date or depth, and plot-to-plot variation was large (e.g. 22.9 ± 20.5 kg NO_3_^−^-N·ha^−1^ in the topsoil under this treatment on August 9). Most compost nitrogen is organically bound and mineralizes slowly; with a C:N ratio of 15, only a small fraction of the 264 kg N·ha^−1^ applied is expected to become available in the first season (Aram and Rangarajan 2005; Tei et al. 2020). In addition, plant-available nitrogen was equalised among treatments by compensatory fertilization. In the 0.30–0.60 m layer, nitrate did not differ among treatments in July or August (Supplementary Table S5). Within this dry season with tensiometer-controlled drip irrigation, the compost hotspot therefore did not increase nitrate below the main rooting zone, in line with studies reporting that compost amendments need not increase nitrogen leaching (Evanylo et al. 2008; Hepperly et al. 2009; D’Hose et al. 2016), although leaching was not measured directly. Soil pH did not respond to any treatment (7.2–7.7) despite the alkaline compost (pH 8.8).

### Plant growth and nitrogen status

High-rate under-root placement slightly reduced plant height in the first weeks after planting: plants were 1.85 cm shorter than in the control on May 25 (0.243 vs 0.262 m) and were still 2.23 cm shorter than the control on June 1 (Fig. 3). From mid-June onward, plant height no longer differed from the control. The low-rate and broadcast treatments did not reduce early growth. The early height reduction coincided with the highest EC in the layer where the compost had been placed. Root growth is sensitive to locally elevated salt concentrations, and plants can temporarily reduce growth until roots have explored less saline soil (Zou et al. 2022). Local salt exposure in the planting hole is therefore a plausible explanation, but plant water status and stress parameters were not measured, and we consider this a hypothesis.

**Fig. 3.**
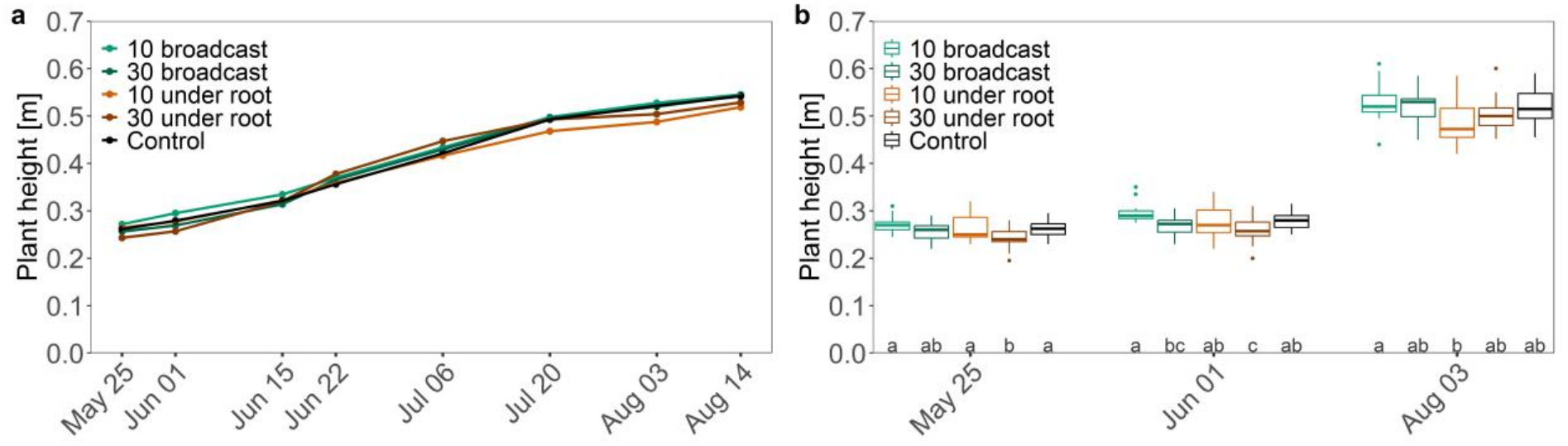
Mean plant height over the growing season (a) and boxplots showing the distribution and median plant height at measurement dates with significant treatment effects (b) for the control and the 10 t·ha^−1^ broadcast, 30 t·ha^−1^ broadcast, 10 t·ha^−1^ under-root and 30 t·ha^−1^ under-root treatments. n = 20 plants per date and treatment. Different letters indicate significant differences between treatments (p < 0.05)

Notably, the early height reduction was not associated with a lower nitrogen status. The chlorophyll index and NBI were higher under high-rate under-root placement than in the control on June 1, the NBI was the highest of all treatments on June 15 (19.54 vs ≈ 13.75), and the chlorophyll index was also higher than in the control on June 22 (Fig. 4). The plants therefore had access to a nutrient-rich zone from early on, and the short growth delay did not reflect nutrient limitation. On August 3, by contrast, the chlorophyll index was lower than in the control. Because these plants carried a larger fruit load in July (see below), and fruits are strong nitrogen sinks, the lower late-season index is more likely a consequence of nitrogen dilution and remobilization to the fruits than of N deficiency (Lemaire et al. 2008).

**Fig. 4.**
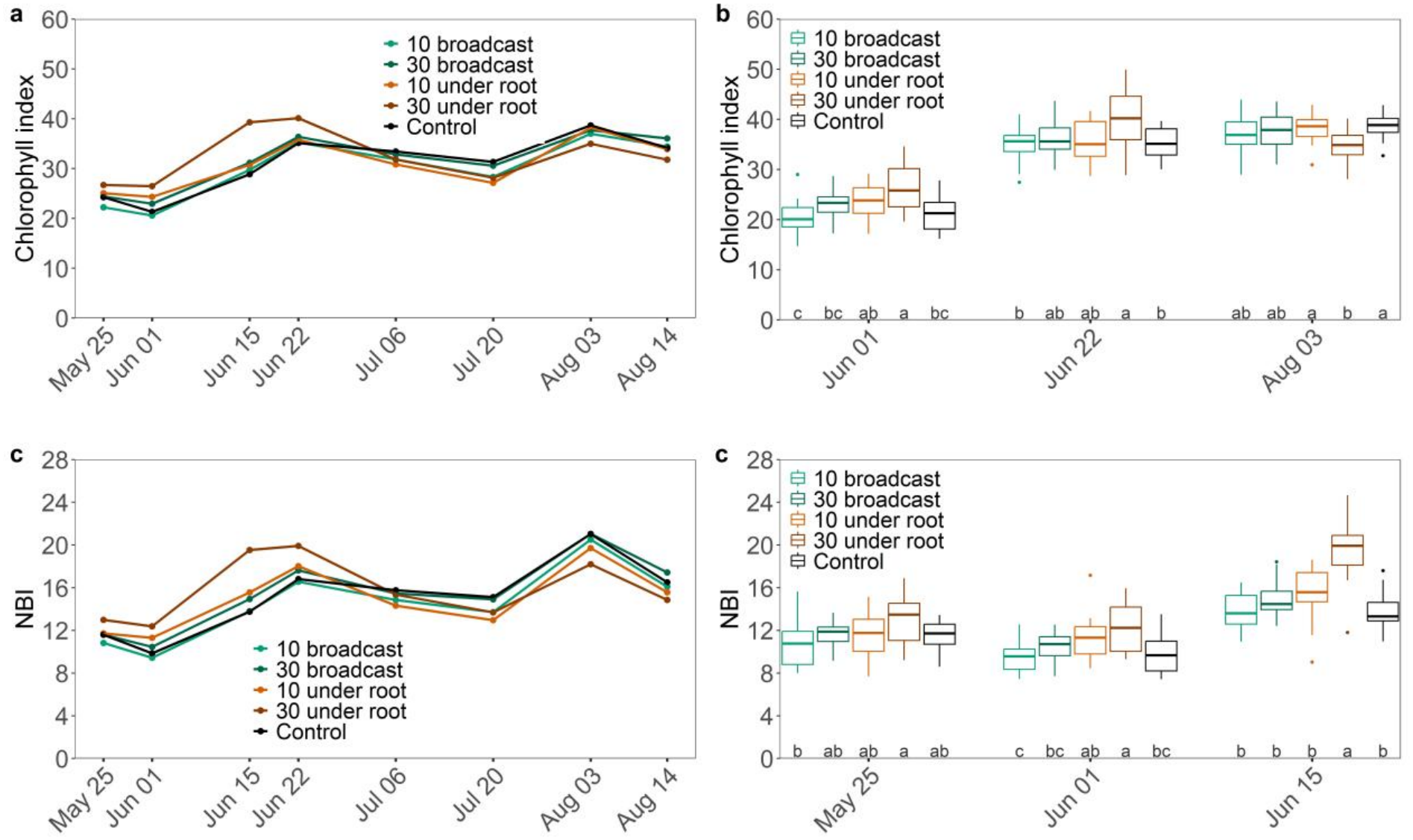
Mean leaf chlorophyll index (a) and nitrogen balance index (NBI, c) over the growing season, and boxplots showing the distribution and median values of leaf chlorophyll index (b) and NBI (d) at measurement dates with significant treatment effects for the five treatments. n = 19–20 plants per date and treatment. Different letters indicate significant differences between treatments (p < 0.05)

### Earlier flowering and fruit set

The most distinct plant response to high-rate under-root placement was earlier reproductive development. On June 22, these plants carried more flowers than the control and both broadcast treatments, and on July 6 they had the highest number of flowers (12.0 vs 8.4 per plant; Fig. 5) and fruits (15.6 vs 9.0 per plant; Fig. 6) of all treatments. Thereafter the pattern reversed for flowers: on July 20 this treatment had fewer flowers than the control, and on August 14 fewer than the 10 t·ha^−1^ broadcast treatment, while fruit numbers converged by mid-August. This sequence of early flowering and fruit set followed by fewer new flowers is characteristic of sweet pepper, in which a high fruit load suppresses further flower development and increases flower and fruit abortion through competition for assimilates (Marcelis et al. 2004). It indicates that the improved early nutrient supply from the root-zone hotspot advanced, rather than delayed, reproductive development. Earlier fruit set could be advantageous in Central Europe, where the harvest period of field-grown bell pepper is limited by autumn temperatures.

**Fig. 5.**
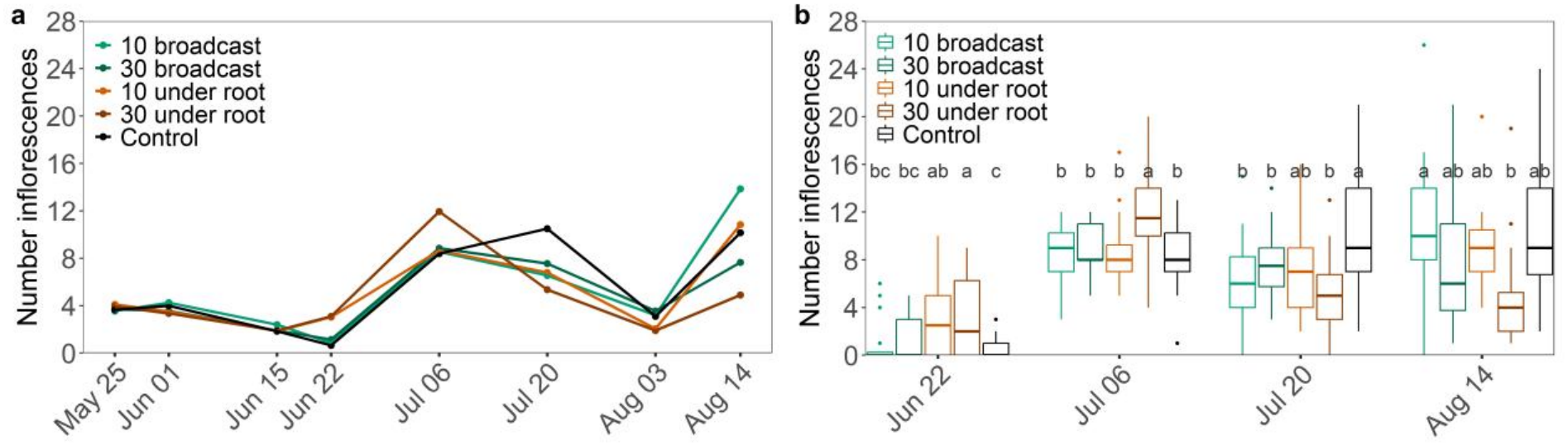
Mean number of flowers per plant over the growing season (a) and boxplots showing the distribution and median number of flowers per plant (b) at measurement dates with significant treatment effects for the five treatments. n = 20 plants per date and treatment. Different letters indicate significant differences between treatments (p < 0.05)

**Fig. 6.**
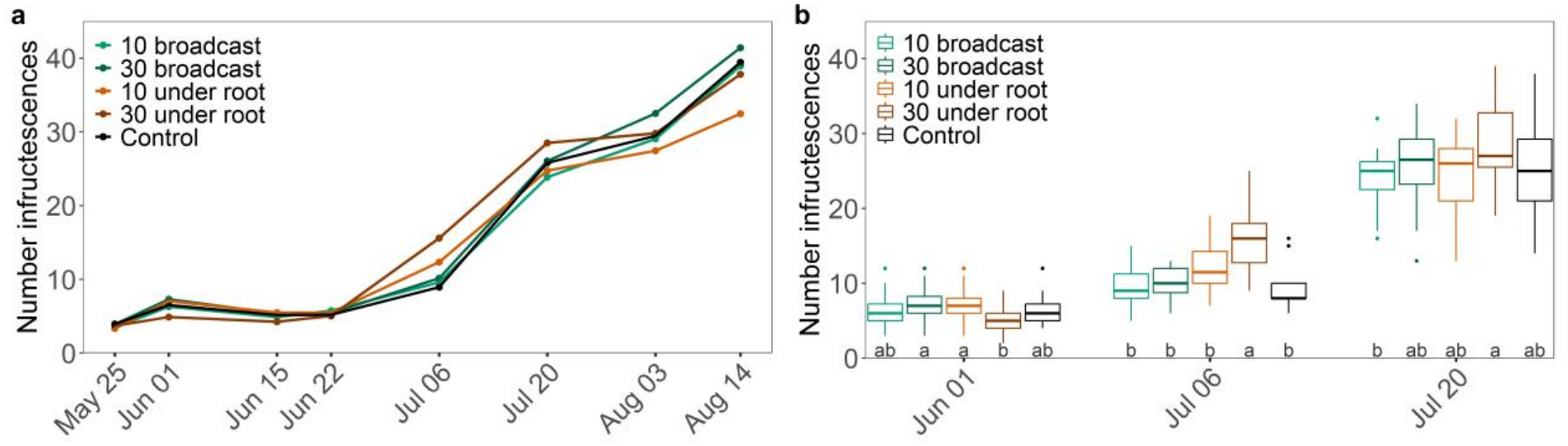
Mean number of fruits per plant over the growing season (a) and boxplots showing the distribution and median number of fruits per plant (b) at measurement dates with significant treatment effects for the five treatments. n = 20 plants per date and treatment. Different letters indicate significant differences between treatments (p < 0.05)

### Yield and biomass at the end of the trial

Marketable fruit yield harvested between July 10 and August 15 did not differ among treatments (0.23– 0.29 kg·plant^−1^; Supplementary Table S6). At the final harvest, green fruits made up most of the fruit mass in all treatments; ripe marketable fruits accounted for only 14–20% of the total fruit fresh mass. Green fruit mass was highest under high-rate under-root placement (1.48 kg·plant^−1^), higher than in both low-rate treatments but not different from the control (1.30 kg·plant^−1^). Total dry matter of fruits and shoots was 11% higher than in the control (0.210 vs 0.190 kg·plant^−1^; Supplementary Table S7), whereas shoot dry matter alone did not differ from the control.

Because the trial ended before most fruits had ripened, the marketable yield data cover only the first part of the harvest season, and the earlier fruit set could not be evaluated as final marketable yield. The absence of a yield effect within this window agrees with reviews showing that organic amendments rarely increase yields when nutrient supply in the control is not limiting (Celestina et al. 2019; Young et al. 2021), as was the case here with equalised nitrogen supply. Yield increases from compost in bell pepper and other vegetables have been reported mainly where compost replaced or supplemented an insufficient nutrient supply (Aram and Rangarajan 2005; Cercioglu 2019; Morra et al. 2021).

### Rate versus placement

Broadcast compost had only minor effects at both rates: apart from higher topsoil SOC under 30 t·ha^−1^ on August 9, soil properties, plant height, N status, flowering, fruit set and yield were similar to the control. The low rate placed under the root raised SOC (1.15 vs 0.83%) and total N (0.10 vs 0.07%) in the 0.15–0.30 m layer on July 6 (two plots), but had no consistent effect on plant performance. Under our conditions, the effects of placement therefore became visible only when combined with the high rate. This is consistent with reviews showing that the benefit of deep or localized nutrient placement depends on the amount placed, crop species and soil conditions (Ma et al. 2009; Wu et al. 2024). Low-dose compost placement has been successful in nutrient-poor soils of semi-arid regions (Guindo et al. 2022; Tekulu et al. 2025), but in a fertile soil with equalised nitrogen supply, 10 t·ha^−1^ placed under the root was apparently insufficient to change nutrient availability measurably.

### Practical implications and limitations

The chemical hotspot created by high-rate under-root placement was also a biological one: in the same plots, this treatment caused the largest shift in rhizosphere bacterial community composition and enriched taxa with predicted nitrate-reducing functions (Córdoba-Agudelo et al. 2026). A carbon- and nitrogen-rich, irrigated compost pocket could therefore favour denitrification and nitrous oxide production (Zhu-Barker et al. 2015), whereas deep fertilizer placement has generally been associated with lower gaseous nitrogen losses (Wu et al. 2024); measuring nitrous oxide fluxes from compost hotspots would be a valuable next step. For practice, under-root placement concentrates compost-derived carbon and nutrients where young roots grow, improving early nitrogen status and advancing fruit set without nitrate accumulation in the subsoil, which makes it of interest for organic vegetable production (Ebrahimi and Zinkernagel 2023). At 30 t FM·ha⁻¹ (≈18.7 t dry matter and ≈264 kg total N·ha⁻¹), under-root placement delivered the clearest benefits; however, as this rate also caused a temporary growth delay after planting and did not increase marketable yield within the harvest window, there is scope to obtain comparable benefits with less compost. Intermediate rates, mechanized placement in the planting row and a full harvest season should therefore be tested. The study covered one season at one site, with four replicate plots per treatment and fewer plots for some soil samplings; soil samples describe the root zone rather than the field average; and plant stress, root growth and nitrogen fluxes were not measured.

## Conclusion

Placing green waste compost under bell pepper transplants at 30 t·ha^−1^ created a root-zone hotspot of organic carbon, nitrogen, phosphorus and potassium that persisted throughout the season, improved early plant nitrogen status and advanced flowering and fruit set, at the cost of a slight and transient height reduction. Broadcasting and the low rate had minor effects. A marketable yield benefit could not be shown within the shortened harvest period and should be tested over a full season and at lower rates.

## Supplementary data

Supplementary Tables S1–S7 and Supplementary Methods S1 are available at HEB online.

## Author contribution statement

TK: investigation, data curation, formal analysis, visualization, writing – original draft, review and editing. DF: writing – original draft, review and editing. MS: investigation, writing – review and editing. JZ: conceptualization, supervision, funding acquisition, writing – original draft, review and editing.

## Acknowledgements

The authors thank Bettina Artelt for her support in the practical supervision and management of the field experiment, the laboratory team of the Department of Soil Science and Plant Nutrition for conducting the soil analyses, and the gardeners of the Department of Vegetable Crops for their care and maintenance of the experimental field.

## Compliance with ethical standards

### Funding

This work was funded by the Master’s programme in Specialized Plant and Horticultural Sciences at Geisenheim University.

### Research involving human participants and/or animals

This article does not contain any studies with human participants or animals performed by any of the authors.

### Data availability

The datasets generated and analysed during the current study are available from the corresponding author on reasonable request.

