## Supplementary Material for "Under-root placement of green waste compost creates a root-zone nutrient hotspot and advances fruit set in field-grown bell pepper"


Tobias Körner, Davide Francioli, Maria Serwetnicka, Jana Zinkernagel – Horticulture, Environment, and Biotechnology


### Supplementary material

**Supplementary Table S1.** Chemical and physical composition of the green waste compost used in the experiment, reported on a fresh-matter basis.

| | |
|---|---|
| Organic matter | 223.00 kg $t^{-1}$ |
| N total | 8.80 kg $t^{-1}$ |
| C:N ratio | 15 |
| $P_2O_5$ total | 4.43 kg $t^{-1}$ |
| $K_2O$ total | 9.80 kg $t^{-1}$ |
| MgO total | 5.55 kg $t^{-1}$ |
| Salt content | 4.03 g $L^{-1}$ |
| pH | 8.8 |
| Dry matter | 62.40% |

**Supplementary Table S2.** Initial soil properties of the experimental field before compost application and planting on May 4, 2023. Values represent means ± standard deviations (n = 20 soil cores per soil layer).

| Soil Layer | $NO_3$-N<br>[kg N $ha^{-1}$] | pH | EC<br>[µS $cm^{-1}$] | C:N Ratio | SOC<br>[%] |
|---|---|---|---|---|---|
| 0–0.15 m | 8.18 ± 1.88 | 7.60 ± 0.07 | 95.55 ± 3.17 | 11.68 ± 0.93 | 1.62 ± 0.26 |
| 0.15–0.3 m | 2.90 ± 0.73 | 7.67 ± 0.03 | 74.25 ± 4.44 | 11.88 ± 2.06 | 1.59 ± 0.07 |

### Supplementary Methods S1. Detailed experimental procedures

#### S1.1 Compost application quantities

The amount of compost applied per plot was adjusted according to the application rate and placement method. For broadcast application, 36 kg FM per plot (3 kg $m^{-2}$) and 12 kg FM per plot (1 kg $m^{-2}$) were applied for the high and low application rates, respectively. For under-root placement, the same total quantities were distributed among the 44 plants per plot, corresponding to 0.818 and 0.272 kg FM per plant for the high and low application rates, respectively.

### S1.2 Seedling production and transplant preparation

Seeds were initially cultivated in a greenhouse at 20–22 °C (day and night) for nine weeks after sowing. Plants were transplanted into 12-cm-diameter pots on March 20. The temperature was gradually reduced to 14–16 °C on April 13 and 8–10 °C on April 24 to acclimate the plants to field conditions. The main flower was removed during the eighth week after sowing. At field transplanting (May 11), plants were supported using strings.

### S1.3 Soil sampling and sample preparation

Four soil samplings were conducted using either a Pürckhauer soil auger or a wider soil auger. Six sampling locations per plot were selected adjacent to plant stems. Sampling was restricted to plants that had not previously been used for plant measurements or harvest assessments. Each designated plant was sampled only once, and sampling holes were refilled with an internally prepared soil–water mixture.

The sampling dates were May 4 (before planting), May 25 (two weeks after planting), July 6 (shortly before most fruits changed from green to red, when source–sink relationships shift and nutrient demand is high (Navarro *et al.*, 2006)), and August 9 (during yield formation). Soil sampling on May 25 also provided the nitrate measurements used for subsequent fertilizer calculations.

Fresh soil samples were homogenized using a custom-built wet mill (Schäfer, Mechernich-Obergartzem, Germany). For nitrate determination, a subsample of fresh soil was collected. The remaining material was dried at 35 °C or at room temperature for at least 48 h, ground using a jaw crusher mill (BB1 A, RETSCH GmbH, Haan, Germany), sieved to 2 mm, and stored in plastic bags for subsequent analyses.

For nitrate determination, 0.1 kg of fresh soil was extracted with 0.4 kg of 0.0125 mol $L^{-1}$ $CaCl_2$ solution (1:4 w/v) in polyethylene bottles by shaking for 1 h. The extracts were filtered (Whatman™ 595 1/2, Ø 270 mm) and analyzed using a FIAstar 5000 Analyzer (Foss GmbH, Rellingen, Germany), following Bassler & Hoffmann (1997). Nitrate was reduced to nitrite, followed by reaction with sulfanilamide to form a colored azo dye. Absorbance was measured photometrically at 540 nm, and nitrogen concentrations were calculated using a calibration curve.

For the third and fourth sampling dates, a smaller auger was used to collect soil samples down to 0.6 m depth. Due to the reduced sample volume, 0.05 kg of fresh soil was used for nitrate determination, and the extraction solution volume was adjusted proportionally.

### S1.4 Soil nutrient analyses

Total soil nitrogen and carbon were determined according to the Dumas combustion method. Approximately 0.0003 kg of air-dried soil was analyzed using a CNS analyzer (Vario MAX cube, Elementar Analysensysteme GmbH, Langenselbold, Germany). For samples with pH $> 7$, inorganic carbon was quantified using the Scheibler method. For samples with pH $\leq 7$, inorganic carbon was assumed negligible. SOC was calculated as the difference between total carbon and inorganic carbon, and the C:N ratio was calculated from SOC and total nitrogen.

For phosphorus and potassium extraction, 0.005 kg of air-dried soil was mixed with 0.1 L of calcium acetate/lactate (CAL) solution (pH 4.1) and a small amount of activated carbon powder. Samples were shaken for 2 h at 165–170 rpm and 20–25 °C. After filtration through phosphorus- and potassium-free folded filters (Grade 131 or 0011/1/2 SS), phosphorus was analyzed using a FIAstar 5000 Analyzer, while potassium was determined using a FP8600 flame photometer (Krüss Optronic GmbH, Hamburg, Germany).

### S1.5 Soil pH and electrical conductivity

For pH determination, 0.02 kg of air-dried soil was suspended in 0.05 L of 0.0125 mol $L^{-1}$ $CaCl_2$ solution and allowed to equilibrate for approximately 2–3 h. Soil pH was measured potentiometrically using a dual pH and conductivity meter equipped with a glass electrode (Mettler Toledo SevenMulti™, Mettler-Toledo GmbH, Greifensee, Switzerland). Electrical conductivity was determined using a soil suspension in distilled water, shaken for 3 h, filtered, and measured using the same instrument.

### S1.6 Plant measurements and biomass determination

Plant height and inflorescence measurements were performed in the early morning until noon. Closed flower buds with tips showing more white than light green coloration were classified as flowers, whereas fading or wilting flowers showing early fruit development were classified as fruits. Fruits were recorded regardless of their ripeness stage.

For spectral measurements, a different young, fully expanded leaf was selected at each assessment date. The selected leaf faced south, and three measurements were taken on its adaxial surface in the upper leaf region. The mean of the three measurements was used for each spectral index.

During weekly fruit harvests, fruits were manually harvested in the morning, retaining approximately 1–1.5 cm of fruit stalk. Non-marketable fruits included those with visible cracks, discoloration, disease-related dents, or other defects. Fresh mass was recorded separately for marketable and non-marketable fruits, whereas dry mass was determined for the total harvested fruit mass.

At the final harvest, plants were cut just above the soil surface. Flowers, fruit buds, and fruits were counted and removed. Vegetative aboveground biomass was washed with tap water, spin-dried, and weighed. Plant material was subsequently cut into smaller pieces and dried in aluminum trays for approximately 20 days in an open-air greenhouse before dry mass determination.

**Supplementary Table S3.** Soil chemical properties in the 0–0.15 m soil layer across compost application treatments and sampling dates in 2023. Values are presented as means ± standard deviations. The n value indicates the number of replicate plots included for each treatment and sampling date. Different letters indicate significant differences between treatments within each sampling date and parameter ($\alpha = 0.05$).

| Treatment | Date | SOC [%] | $N_{Total}$ [%] | C:N Ratio | $NO_3^-$ [kg N $ha^{-1}$] | $P_2O_5$ [mg 100 $g^{-1}$] | $K_2O$ [mg 100 $g^{-1}$] | pH | EC [µS $cm^{-1}$] | n |
|---|---|---|---|---|---|---|---|---|---|---|
| Low-rate broadcast | May 4 | 1.10 ± 0.21 [a] | 0.09 ± 0.01 [a] | 11.82 ± 0.67 [a] | 8.78 ± 1.84 [a] | 61.75 ± 3.76 [a] | 37.00 ± 1.49 [a] | 7.65 ± 0.10 [a] | 96.65 ± 5.13 [a] | 4 |
| | May 25 | 1.64 ± 1.12 [a] | 0.12 ± 0.04 [b] | 13.30 ± 4.15 [a] | 26.88 ± 8.93 [a] | 63.15 ± 5.13 [b] | 39.95 ± 2.44 [b] | 7.45 ± 0.30 [a] | 164.95 ± 26.98 [b] | 4 |
| | Jul 6 | 1.00 ± 0.29 [b] | 0.09 ± 0.02 [b] | 11.40 ± 1.47 [a] | 14.37 ± 9.79 [a] | | | 7.55 ± 0.05 [a] | 120.17 ± 14.38 [ab] | 3 |
| | Aug 9 | 1.12 ± 0.09 [bc] | 0.09 ± 0.00 [ab] | 12.20 ± 0.60 [a] | 19.03 ± 14.06 [a] | 74.40 ± 3.12 [ab] | 30.57 ± 1.81 [a] | 7.57 ± 0.06 [a] | 174.70 ± 16.47 [a] | 3 |
| High-rate broadcast | May 4 | 1.14 ± 0.06 [a] | 0.09 ± 0.00 [a] | 12.28 ± 0.10 [a] | 8.47 ± 1.70 [a] | 61.45 ± 1.41 [a] | 36.77 ± 1.82 [a] | 7.55 ± 0.06 [a] | 96.62 ± 3.41 [a] | 4 |
| | May 25 | 2.02 ± 0.86 [a] | 0.13 ± 0.03 [b] | 14.93 ± 3.30 [a] | 30.10 ± 14.63 [a] | 66.28 ± 4.16 [b] | 46.65 ± 2.12 [b] | 7.33 ± 0.28 [a] | 209.45 ± 30.26 [ab] | 4 |
| | Jul 6 | 1.56 ± 0.31 [b] | 0.12 ± 0.01 [b] | 13.47 ± 1.50 [a] | 15.57 ± 4.99 [a] | | | 7.41 ± 0.16 [a] | 156.97 ± 29.05 [ab] | 4 |
| | Aug 9 | 1.45 ± 0.13 [ab] | 0.11 ± 0.00 [ab] | 12.93 ± 0.83 [a] | 14.15 ± 6.28 [a] | 77.70 ± 6.08 [ab] | 34.30 ± 5.14 [a] | 7.53 ± 0.05 [a] | 162.78 ± 37.85 [a] | 4 |
| Low-rate under-root | May 4 | 0.93 ± 0.09 [a] | 0.08 ± 0.00 [a] | 11.68 ± 1.15 [a] | 7.57 ± 1.89 [a] | 61.92 ± 2.00 [a] | 36.33 ± 0.74 [a] | 7.60 ± 0.00 [a] | 93.88 ± 2.28 [a] | 4 |
| | May 25 | 2.17 ± 0.73 [a] | 0.15 ± 0.02 [ab] | 14.22 ± 3.02 [a] | 26.68 ± 3.24 [a] | 70.35 ± 5.96 [ab] | 44.58 ± 3.61 [b] | 7.42 ± 0.17 [a] | 186.82 ± 30.11 [ab] | 4 |
| | Jul 6 | 1.92 ± 0.36 [ab] | 0.14 ± 0.01 [b] | 13.20 ± 1.84 [a] | 11.10 ± 5.37 [a] | | | 7.46 ± 0.21 [a] | 138.10 ± 1.84 [ab] | 2 |
| | Aug 9 | 1.28 ± 0.14 [abc] | 0.10 ± 0.01 [ab] | 12.25 ± 0.35 [a] | 24.60 ± 13.01 [a] | 78.40 ± 1.56 [ab] | 30.85 ± 3.18 [a] | 7.50 ± 0.00 [a] | 183.30 ± 9.48 [a] | 2 |
| High-rate under-root | May 4 | 0.94 ± 0.01 [a] | 0.08 ± 0.00 [a] | 12.15 ± 1.03 [a] | 8.38 ± 2.48 [a] | 62.20 ± 2.61 [a] | 35.90 ± 2.72 [a] | 7.62 ± 0.05 [a] | 95.85 ± 2.65 [a] | 4 |
| | May 25 | 3.51 ± 1.69 [a] | 0.23 ± 0.09 [a] | 14.62 ± 1.77 [a] | 37.73 ± 9.58 [a] | 78.35 ± 11.54 [a] | 69.28 ± 17.58 [a] | 7.33 ± 0.30 [a] | 298.50 ± 108.24 [a] | 4 |
| | Jul 6 | 2.79 ± 1.11 [a] | 0.23 ± 0.06 [a] | 11.83 ± 1.83 [a] | 13.87 ± 6.69 [a] | | | 7.47 ± 0.21 [a] | 181.97 ± 22.25 [a] | 3 |
| | Aug 9 | 2.03 ± 0.38 [a] | 0.16 ± 0.05 [a] | 13.00 ± 1.65 [a] | 22.87 ± 20.49 [a] | 88.17 ± 7.31 [a] | 35.53 ± 4.01 [a] | 7.53 ± 0.06 [a] | 186.83 ± 35.03 [a] | 3 |
| Control | May 4 | 0.94 ± 0.11 [a] | 0.08 ± 0.01 [a] | 11.07 ± 0.78 [a] | 7.70 ± 2.49 [a] | 59.23 ± 2.31 [a] | 34.92 ± 1.25 [a] | 7.55 ± 0.06 [a] | 94.78 ± 3.03 [a] | 4 |
| | May 25 | 2.37 ± 1.30 [a] | 0.13 ± 0.05 [b] | 16.98 ± 3.23 [a] | 22.62 ± 3.49 [a] | 63.38 ± 6.57 [b] | 37.30 ± 3.92 [b] | 7.20 ± 0.36 [a] | 209.40 ± 78.08 [ab] | 4 |
| | Jul 6 | 1.25 ± 0.38 [b] | 0.09 ± 0.01 [b] | 13.35 ± 2.40 [a] | 10.65 ± 3.52 [a] | | | 7.49 ± 0.19 [a] | 121.70 ± 20.46 [b] | 4 |
| | Aug 9 | 0.78 ± 0.30 [c] | 0.07 ± 0.02 [b] | 11.28 ± 1.36 [a] | 9.78 ± 10.11 [a] | 69.20 ± 3.91 [b] | 26.62 ± 3.32 [a] | 7.57 ± 0.05 [a] | 160.30 ± 34.41 [a] | 4 |

**Supplementary Table S4.** Soil chemical properties in the 0.15–0.30 m soil layer across compost application treatments and sampling dates in 2023. Values are presented as means ± standard deviations. The n value indicates the number of replicate plots included for each treatment and sampling date. Different lowercase letters indicate significant differences between treatments within each sampling date and parameter ($α = 0.05$).

| Treatment | Date | SOC<br>[%] | $N_{Total}$<br>[%] | C:N Ratio | $NO_3^-$<br>[kg N $ha^{-1}$] | $P_2O_5$<br>[mg 100 $g^{-1}$] | $K_2O$<br>[mg 100 $g^{-1}$] | pH | EC<br>[µS $cm^{-1}$] | n |
|---|---|---|---|---|---|---|---|---|---|---|
| Low-rate broadcast | May 4 | 1.01 ± 0.21 [a] | 0.08 ± 0.02 [a] | 11.97 ± 2.16 [a] | 2.67 ± 0.65 [a] | 59.55 ± 3.67 [a] | 27.25 ± 0.49 [a] | 7.65 ± 0.06 [a] | 73.55 ± 2.05 [a] | 4 |
| | May 25 | 0.98 ± 0.10 [a] | 0.08 ± 0.00 [a] | 12.65 ± 1.03 [a] | 9.85 ± 4.69 [a] | 58.67 ± 2.69 [a] | 30.77 ± 2.01 [b] | 7.62 ± 0.10 [a] | 98.00 ± 11.29 [b] | 4 |
| | Jul 6 | 0.84 ± 0.04 [b] | 0.07 ± 0.01 [bc] | 11.43 ± 0.81 [a] | 4.23 ± 2.76 [a] | | | 7.67 ± 0.15 [a] | 89.13 ± 5.69 [a] | 3 |
| | Aug 9 | 0.94 ± 0.14 [ab] | 0.07 ± 0.00 [ab] | 12.43 ± 1.05 [a] | 3.67 ± 1.27 [a] | 79.50 ± 8.92 [a] | 28.17 ± 3.11 [c] | 7.60 ± 0.10 [a] | 106.70 ± 3.35 [bc] | 3 |
| High-rate broadcast | May 4 | 1.05 ± 0.09 [a] | 0.09 ± 0.01 [a] | 11.80 ± 1.88 [a] | 2.62 ± 0.85 [a] | 59.88 ± 3.17 [a] | 26.80 ± 2.27 [a] | 7.60 ± 0.00 [a] | 74.30 ± 3.28 [a] | 4 |
| | May 25 | 0.90 ± 0.04 [a] | 0.07 ± 0.00 [a] | 12.40 ± 0.73 [a] | 9.18 ± 3.12 [a] | 57.90 ± 3.04 [a] | 30.12 ± 0.82 [b] | 7.65 ± 0.10 [a] | 94.33 ± 3.73 [b] | 4 |
| | Jul 6 | 0.86 ± 0.04 [b] | 0.08 ± 0.00 [bc] | 11.07 ± 0.51 [a] | 3.35 ± 1.04 [a] | | | 7.63 ± 0.04 [a] | 89.28 ± 2.31 [a] | 4 |
| | Aug 9 | 0.82 ± 0.03 [b] | 0.07 ± 0.00 [b] | 12.35 ± 0.79 [a] | 3.90 ± 0.55 [a] | 70.80 ± 5.19 [a] | 28.25 ± 3.24 [c] | 7.60 ± 0.00 [a] | 99.65 ± 3.85 [c] | 4 |
| Low-rate under-root | May 4 | 0.84 ± 0.07 [a] | 0.07 ± 0.00 [a] | 11.60 ± 0.91 [a] | 2.80 ± 0.57 [a] | 59.48 ± 2.49 [a] | 28.75 ± 2.55 [a] | 7.67 ± 0.05 [a] | 76.65 ± 1.91 [a] | 4 |
| | May 25 | 1.15 ± 0.14 [a] | 0.09 ± 0.00 [a] | 13.15 ± 1.40 [a] | 10.80 ± 3.51 [a] | 59.77 ± 2.77 [a] | 34.42 ± 2.73 [ab] | 7.67 ± 0.13 [a] | 106.38 ± 7.97 [ab] | 4 |
| | Jul 6 | 1.15 ± 0.02 [a] | 0.10 ± 0.01 [a] | 12.15 ± 0.64 [a] | 3.20 ± 0.28 [a] | | | 7.67 ± 0.01 [a] | 102.05 ± 15.34 [a] | 2 |
| | Aug 9 | 1.05 ± 0.05 [ab] | 0.08 ± 0.01 [ab] | 13.20 ± 0.57 [a] | 4.25 ± 1.06 [a] | 74.65 ± 3.89 [a] | 33.05 ± 2.33 [b] | 7.70 ± 0.00 [a] | 108.80 ± 4.38 [b] | 2 |
| High-rate under-root | May 4 | 0.83 ± 0.05 [a] | 0.07 ± 0.00 [a] | 11.82 ± 0.70 [a] | 2.60 ± 0.74 [a] | 57.90 ± 3.18 [a] | 27.02 ± 1.73 [a] | 7.65 ± 0.10 [a] | 73.25 ± 1.86 [a] | 4 |
| | May 25 | 1.22 ± 0.27 [a] | 0.10 ± 0.02 [a] | 12.27 ± 0.59 [a] | 18.30 ± 7.86 [a] | 61.40 ± 4.15 [a] | 43.50 ± 11.23 [a] | 7.57 ± 0.05 [a] | 145.50 ± 38.44 [a] | 4 |
| | Jul 6 | 0.91 ± 0.08 [b] | 0.08 ± 0.01 [ab] | 10.97 ± 0.35 [a] | 3.30 ± 0.36 [a] | | | 7.63 ± 0.01 [a] | 99.53 ± 7.09 [a] | 3 |
| | Aug 9 | 1.30 ± 0.28 [a] | 0.12 ± 0.03 [a] | 11.43 ± 0.84 [a] | 5.17 ± 1.25 [a] | 83.33 ± 6.53 [a] | 40.67 ± 2.08 [a] | 7.73 ± 0.12 [a] | 126.17 ± 7.35 [a] | 3 |
| Control | May 4 | 0.95 ± 0.19 [a] | 0.08 ± 0.01 [a] | 12.70 ± 2.18 [a] | 2.62 ± 0.93 [a] | 57.52 ± 2.74 [a] | 26.35 ± 1.76 [a] | 7.65 ± 0.06 [a] | 74.83 ± 2.49 [a] | 4 |
| | May 25 | 0.94 ± 0.07 [a] | 0.08 ± 0.01 [a] | 12.60 ± 1.08 [a] | 8.10 ± 1.65 [a] | 57.38 ± 3.17 [a] | 30.05 ± 3.69 [b] | 7.65 ± 0.10 [a] | 92.08 ± 4.39 [b] | 4 |
| | Jul 6 | 0.83 ± 0.05 [b] | 0.07 ± 0.00 [c] | 11.90 ± 0.77 [a] | 2.85 ± 0.25 [a] | | | 7.68 ± 0.06 [a] | 84.95 ± 2.73 [a] | 4 |
| | Aug 9 | 0.84 ± 0.06 [b] | 0.07 ± 0.00 [b] | 11.85 ± 0.45 [a] | 2.77 ± 0.35 [a] | 65.97 ± 4.52 [a] | 28.27 ± 4.18 [c] | 7.65 ± 0.10 [a] | 100.53 ± 3.19 [c] | 4 |

**Supplementary Table S5.** Soil chemical properties in the 0.30–0.60 m soil layer across compost application treatments and sampling dates in 2023. Values are presented as means ± standard deviations. The n value indicates the number of replicate plots included for each treatment and sampling date. Different letters indicate significant differences between treatments within each sampling date and parameter ($\alpha = 0.05$).

| Treatment | Date | SOC [%] | $N_{Total}$ [%] | C:N Ratio | $NO_3^-$ [kg N $ha^{-1}$] | $P_2O_5$ [mg 100 $g^{-1}$] | $K_2O$ [mg 100 $g^{-1}$] | pH | EC [µS $cm^{-1}$] | n |
|---|---|---|---|---|---|---|---|---|---|---|
| Low-rate broadcast | Jul 6 | 0.83 ± 0.05 [a] | 0.07 ± 0.01 [a] | 11.93 ± 1.36 [a] | 10.93 ± 9.89 [a] | | | 7.63 ± 0.13 [a] | 89.80 ± 24.20 [a] | 3 |
| | Aug 9 | 0.75 ± 0.05 [a] | 0.06 ± 0.00 [a] | 13.70 ± 2.19 [a] | 3.37 ± 0.50 [a] | 67.17 ± 3.20 [a] | 24.23 ± 4.08 [a] | 7.60 ± 0.00 [a] | 95.53 ± 6.50 [a] | 3 |
| High-rate broadcast | Jul 6 | 0.74 ± 0.02 [a] | 0.07 ± 0.00 [a] | 11.03 ± 1.09 [a] | 4.05 ± 0.39 [a] | | | 7.58 ± 0.03 [a] | 81.28 ± 5.37 [a] | 4 |
| | Aug 9 | 0.76 ± 0.12 [a] | 0.06 ± 0.01 [a] | 12.78 ± 0.57 [a] | 4.27 ± 1.37 [a] | 67.27 ± 4.15 [a] | 24.15 ± 2.03 [a] | 7.62 ± 0.05 [a] | 98.05 ± 5.14 [a] | 4 |
| Low-rate under-root | Jul 6 | 0.78 ± 0.07 [a] | 0.06 ± 0.00 [a] | 12.95 ± 1.20 [a] | 4.00 ± 1.41 [a] | | | 7.59 ± 0.04 [a] | 79.70 ± 4.53 [a] | 2 |
| | Aug 9 | 0.69 ± 0.07 [a] | 0.06 ± 0.00 [a] | 11.95 ± 0.35 [a] | 3.65 ± 0.78 [a] | 65.35 ± 1.20 [a] | 23.50 ± 0.99 [a] | 7.65 ± 0.07 [a] | 99.25 ± 8.84 [a] | 2 |
| High-rate under-root | Jul 6 | 0.78 ± 0.05 [a] | 0.06 ± 0.00 [a] | 13.07 ± 0.81 [a] | 3.33 ± 0.93 [a] | | | 7.52 ± 0.20 [a] | 87.60 ± 4.00 [a] | 3 |
| | Aug 9 | 0.72 ± 0.12 [a] | 0.06 ± 0.00 [a] | 13.07 ± 1.63 [a] | 3.30 ± 0.30 [a] | 70.17 ± 3.96 [a] | 25.03 ± 2.90 [a] | 7.63 ± 0.06 [a] | 102.63 ± 5.14 [a] | 3 |
| Control | Jul 6 | 0.80 ± 0.05 [a] | 0.06 ± 0.01 [a] | 12.40 ± 1.54 [a] | 4.67 ± 1.60 [a] | | | 7.56 ± 0.06 [a] | 77.42 ± 1.79 [a] | 4 |
| | Aug 9 | 0.77 ± 0.02 [a] | 0.06 ± 0.00 [a] | 12.85 ± 0.93 [a] | 3.88 ± 0.73 [a] | 68.12 ± 2.64 [a] | 24.90 ± 3.06 [a] | 7.65 ± 0.06 [a] | 96.60 ± 4.53 [a] | 4 |

**Supplementary Table S6.** Fresh matter (FM) of marketable fruit yield, remaining green fruits, and aboveground vegetative biomass at the final harvest (August 15–16, 2023), expressed per plant. Total fresh matter represents the sum of these components. Values are presented as means ± standard deviations. Different letters indicate significant differences between treatments ($\alpha = 0.05$).

| Date | Treatment | FM Marketable Fruit Mass [kg] | FM Green Fruit Mass [kg] | FM Aboveground Plant Biomass [kg] | Total FM Aboveground Biomass and Fruit Mass [kg] | n |
|---|---|---|---|---|---|---|
| Aug 15 & 16 | Low-rate broadcast | $0.287 \pm 0.158^{a}$ | $1.183 \pm 0.289^{b}$ | $0.490 \pm 0.076^{ab}$ | $1.959 \pm 0.347^{b}$ | 20 |
| | High-rate broadcast | $0.262 \pm 0.107^{a}$ | $1.344 \pm 0.200^{ab}$ | $0.503 \pm 0.097^{ab}$ | $2.109 \pm 0.261^{ab}$ | 20 |
| | Low-rate under-root | $0.256 \pm 0.131^{a}$ | $1.208 \pm 0.213^{b}$ | $0.454 \pm 0.057^{b}$ | $1.918 \pm 0.196^{b}$ | 20 |
| | High-rate under-root | $0.243 \pm 0.244^{a}$ | $1.478 \pm 0.316^{a}$ | $0.522 \pm 0.060^{a}$ | $2.243 \pm 0.305^{a}$ | 20 |
| | Control | $0.227 \pm 0.074^{a}$ | $1.304 \pm 0.144^{ab}$ | $0.493 \pm 0.060^{ab}$ | $2.024 \pm 0.175^{ab}$ | 20 |

**Supplementary Table S7.** Dry matter (DM) of marketable fruit yield, remaining green fruits, and aboveground vegetative biomass at the final harvest (August 15–16, 2023), expressed per plant. Total dry matter represents the sum of these components. Values are presented as means ± standard deviations. Each treatment comprised 20 harvested plants (n = 20). Different letters indicate significant differences between treatments ($\alpha = 0.05$).

| Date | Treatment | DM Marketable Fruit Mass [kg] | DM Green Fruit Mass [kg] | DM Aboveground Plant Biomass [kg] | Total DM Aboveground Biomass and Fruit Mass [kg] | n |
|---|---|---|---|---|---|---|
| Aug 15 & 16 | Low-rate broadcast | $0.029 \pm 0.014^{a}$ | $0.077 \pm 0.015^{b}$ | $0.084 \pm 0.012^{ab}$ | $0.190 \pm 0.026^{ab}$ | 20 |
| | High-rate broadcast | $0.027 \pm 0.010^{a}$ | $0.087 \pm 0.014^{ab}$ | $0.086 \pm 0.013^{ab}$ | $0.201 \pm 0.022^{ab}$ | 20 |
| | Low-rate under-root | $0.026 \pm 0.013^{a}$ | $0.084 \pm 0.015^{ab}$ | $0.078 \pm 0.008^{b}$ | $0.188 \pm 0.016^{b}$ | 20 |
| | High-rate under-root | $0.025 \pm 0.023^{a}$ | $0.094 \pm 0.020^{a}$ | $0.090 \pm 0.008^{a}$ | $0.210 \pm 0.023^{a}$ | 20 |
| | Control | $0.024 \pm 0.007^{a}$ | $0.082 \pm 0.013^{ab}$ | $0.084 \pm 0.009^{ab}$ | $0.190 \pm 0.018^{b}$ | 20 |
